# Topology of the human navigation network at rest tracks improvements in spatial navigation ability

**DOI:** 10.64898/2026.12.15.774431

**Authors:** Luise P. Graichen, Marla S. I. Pinkert, Lars Keuter, Isabella C. Wagner

## Abstract

Spatial navigation relies on coordinated interactions among distributed brain regions, such as the medial temporal lobe, retrosplenial cortex, occipital and prefrontal regions. The topology of this so-called “navigation network” was previously linked to self-reported navigation ability across individuals. However, whether network topology relates to spatial navigation performance obtained with well-defined laboratory tasks remains unclear. Eighty participants underwent resting-state functional magnetic resonance imaging (fMRI) and completed an object-location task on two consecutive days, allowing us to distinguish between initial navigation improvement during training (day 1) and stable navigation performance (day 2). Using fMRI data, we defined the nodes of the spatial navigation network and used graph-theoretical measures to characterise its topological features. The bilateral retrosplenial cortex, right posterior cingulate cortex, left posterior medial temporal lobe, and the right anterior thalamus emerged as network hubs. Critically, initial navigation improvement (but not stable or self-reported navigation) was significantly associated with lower betweenness centrality of the left retrosplenial cortex. Our findings identify the retrosplenial cortex as a central component within the human navigation network that may be particularly relevant for learning to navigate in new environments.

## Introduction

Spatial navigation describes the ability to move through an environment in order to reach a desired goal location. It requires the coordination of multiple cognitive processes, combining incoming sensory input with memory-based representations of landmarks and routes (Epstein et al., 2017). The hippocampus and adjacent medial temporal lobe regions are central to spatial navigation, supporting allocentric, world-centred representations that are associated with the activity of underlying spatially-tuned cells (Hafting et al., 2005; O’Keefe & Dostrovsky, 1971; Sargolini et al., 2006; Solstad et al., 2008). Going beyond the medial temporal lobe, recent work emphasises an account of spatial navigation that capitalises on the functional connectivity among distributed brain regions (Ekstrom & Hill, 2023) that can be assessed with resting-state functional magnetic resonance imaging (fMRI; Van Den Heuvel & Hulshoff Pol, 2010). The so-called “navigation network” spans the medial temporal lobe, parietal and occipital cortices, the thalamus, and the prefrontal cortex, with the retrosplenial cortex acting as a network hub (Ekstrom et al., 2017). Within this network, the parietal cortex is known to support egocentric, self-centred representations (Byrne et al., 2007), while the retrosplenial cortex is thought to interface between allocentric and egocentric reference frames, and was also shown to contribute to scene construction (Ekstrom et al., 2017; Mitchell et al., 2018; Vann et al., 2009). Together with the medial temporal lobe, retrosplenial and parietal regions are thought to support the tracking of one’s own position in space. Lesion studies further highlight the importance of network connectivity by showing that damage to individual regions can alter neural activity and connectivity elsewhere. For instance, hippocampal lesions substantially reduced neural activity in the retrosplenial cortex in rodents (Albasser et al., 2007), and hippocampal damage affected functional connectivity between the hippocampus, the posterior cingulate cortex, and other brain regions involved in spatial navigation in humans (Henson et al., 2016). Neuroimaging studies also support a network-based account, showing that the neural representations of one’s current location in space, the distances between locations, one’s heading direction and future goal locations appear distributed across multiple brain regions (Brown et al., 2016; Ekstrom et al., 2017; Sulpizio et al., 2014).

Spatial navigation ability is highly idiosyncratic (Ishikawa & Montello, 2006; Weisberg & Newcombe, 2016; Zanchi et al., 2022). Individual differences were previously linked to age and biological sex (older individuals and biological females typically show lower spatial navigation performance in specific tasks; Munion et al., 2019; Van Der Ham & Claessen, 2020), as well as childhood experiences and the characteristics of early environments (individuals who grew up in rural areas are better in navigating larger, more complex environments than those with an urban upbringing; Coutrot et al., 2022; Spiers et al., 2023). Importantly, Kong and colleagues (2017) linked individual spatial navigation ability to fMRI-based connectivity of the navigation network at rest, reflecting how this network is intrinsically organised. They used graph-theoretical measures to describe network topology across participants, that is, how connections between regional nodes were organised within the network (Bullmore & Sporns, 2009). Results showed that specific graph-theoretical indices (such as higher “modularity” and “small-worldness”) were associated with higher self-reported spatial navigation ability. The modularity index captures the formation of densely connected sub-networks, while small-worldness reflects the combination of local clustering and short paths within the larger network. The authors also reported higher “betweenness centrality” of the right retrosplenial cortex, which was associated with higher self-reported spatial navigation ability. Betweenness centrality quantifies how often a region lies on the shortest paths between others and is typically used to identify hub regions (Bullmore & Sporns, 2009; Medaglia, 2017). However, self-report measures do not necessarily reflect how individuals actually perform when learning and retrieving spatial locations, which can be assessed in controlled laboratory settings (Topete et al., 2025). Here, we used a well-established spatial navigation task and asked whether performance was associated with the topology of the navigation network across individuals.

Eighty participants were invited to the laboratory on two separate study days (24 hours apart). On day 1, participants completed two training runs of an object-location task (comparable to Doeller et al., 2010; Kunz et al., 2015; Stangl et al., 2018) in which they navigated towards different objects within a virtual reality arena and were asked to indicate their correct location (participants received visual feedback on how far away their indicated location was from the actual object location and thus learned through trial-and-error; **Fig. 2B**). Navigation performance was quantified as the distance error between the indicated and correct object locations, with smaller errors indicating better performance. On day 2, participants underwent resting-state fMRI, followed by two runs of the same spatial navigation task. This allowed us to verify whether individuals were still proficient in recalling the previously trained object-location associations. Moreover, we were able to distinguish initial navigation improvement (training runs on day 1) from stable navigation performance after 24-hour consolidation (day 2). We reasoned that performance during initial navigation would be particularly well suited to distinguishing between individuals with high vs low spatial navigation ability, whereas individual differences would likely be less pronounced once a stable performance level was reached. Using the resting-state fMRI data, we first characterised the navigation network in terms of its global topological features and potential hub regions. To replicate and extend findings from Kong and colleagues (2017), we then examined associations between network topology and both self-reported navigation ability assessed using the Santa Barbara Sense of Direction Scale (SBSOD; Hegarty et al., 2002) and experimentally measured navigation performance. We hypothesised that greater network modularity and small-worldness, as well as higher betweenness centrality of the retrosplenial cortex, would be associated with higher self-reported navigation ability. We further expected that these topological features would be associated with better performance on the object-location task, particularly during initial navigation training.

## Results

### Topological features of the navigation network

We first examined the functional interactions among brain regions implicated in spatial navigation, including the medial temporal lobe and posterior medial regions (Li et al., 2021; Qiu et al., 2019). Based on prior work suggesting a core “navigation network” (Ekstrom et al., 2017), we defined 16 seed regions as network nodes. For each participant, we extracted blood-oxygen level dependent (BOLD) signal time courses from each node during resting-state and computed pairwise partial correlations to obtain functional connectivity matrices (see Methods for details). We next thresholded each matrix to retain the top 20% of partial correlations and binarised the result, yielding an unweighted, undirected adjacency matrix per participant. To assess network topology at the group level, we averaged the individual connectivity matrices and obtained a mean connectivity matrix. This mean matrix was then thresholded (top 20%) to derive a mean navigation network (see **Figure 1 A-C**). Based on this, we quantified global topological features (modularity and small-worldness) and the centrality of specific nodes (betweenness centrality).

**Figure 1.**
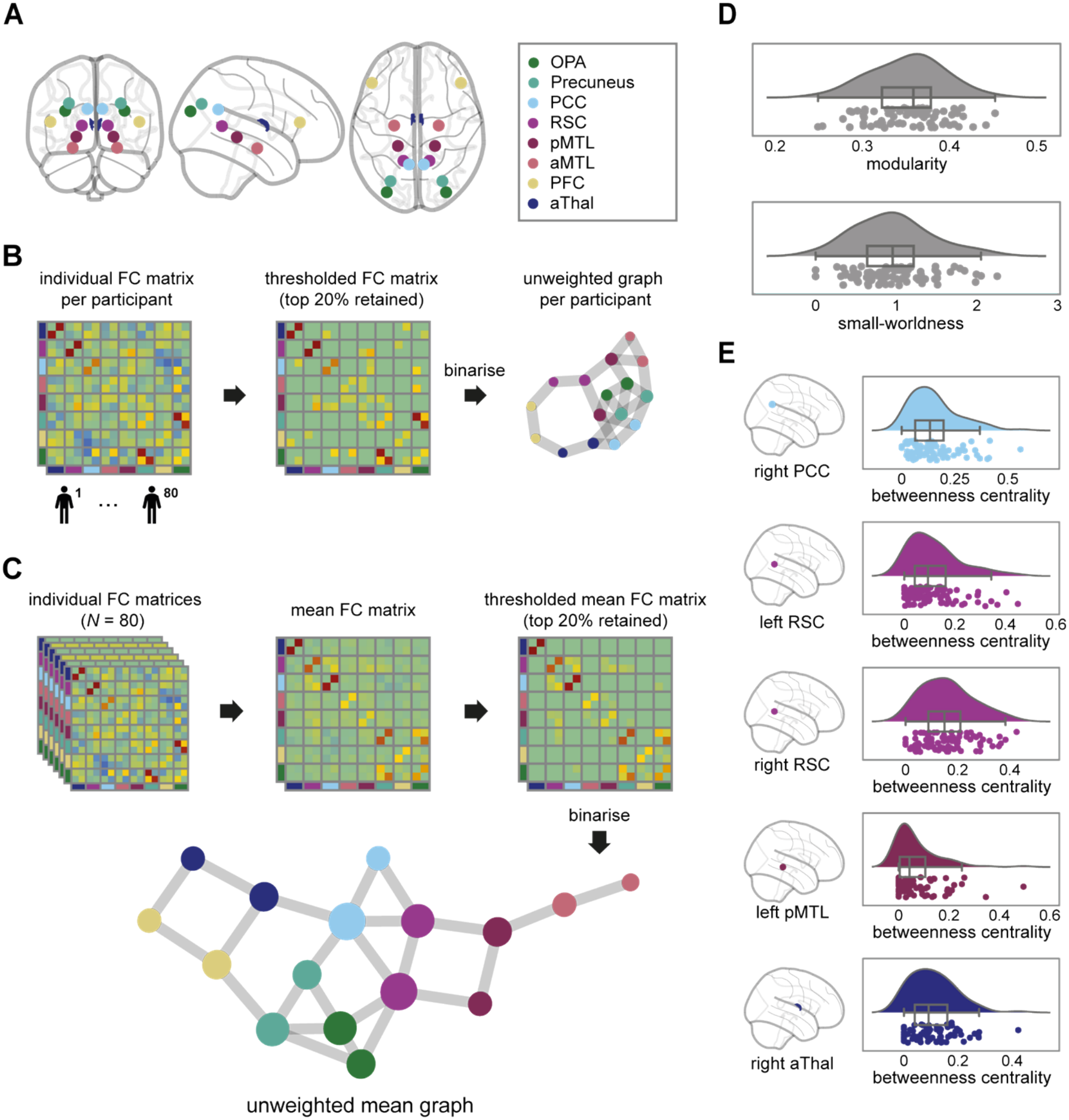
Network construction and topological features of the navigation network. **A.** Location of the 16 network nodes, with colours indicating the corresponding anatomical regions. **B.** Construction of individual navigation networks from resting-state fMRI data (see Figure 2A for the study timeline). Each participant’s functional connectivity (FC) matrix was proportionally thresholded to retain the strongest 20% of connections and binarised to obtain an unweighted graph per participant. **C.** Construction of the mean navigation network based on all participants. Individual FC matrices (*N* = 80) were averaged, proportionally thresholded to retain the strongest 20% of connections, and binarised to obtain an unweighted mean graph. Node size represents node degree, defined as the number of connections per node. **D.** Distributions of values for modularity and small-worldness of individual navigation networks across participants. Boxplots indicate the median and interquartile range. Data points represent individual participants. **E.** Distributions of betweenness-centrality values across participants (*N* = 80) for the five regions that were identified as hubs in the mean navigation network: the right posterior cingulate cortex (PCC), bilateral retrosplenial cortex (RSC), left posterior medial temporal lobe (pMTL), and right anterior thalamus (aThal).

First, we identified four sub-networks within the mean navigation network. These comprised (1) the bilateral prefrontal cortex and anterior thalamus, (2) the bilateral posterior cingulate and retrosplenial cortices, (3) the bilateral anterior and posterior medial temporal lobe, and (4) the bilateral occipital place area and precuneus. The division into these four sub-networks yielded a modularity score of *Q* = 0.44. For comparison, modularity values between 0.3 and 0.7 have been described as typical of networks with pronounced modular structure (Newman & Girvan, 2004). To test whether the observed modularity in the mean network was higher than expected by chance, we compared its modularity with that of 1,000 random reference networks. These networks preserved the number of connections per node while rearranging which nodes were connected to one another. We found, however, that the mean network was not significantly more modular than the random networks (*z* = 0.56, *p* = .281). We also calculated modularity separately for each participant. Individual modularity scores ranged from 0.25 to 0.45 (*M* = 0.35, *SD* = 0.04; **Figure 1E**). Overall, individual networks differed in modularity, but we found no evidence for a particularly strong modular structure in the mean navigation network.

Second, we asked whether the mean navigation network showed small-worldness, which combines high local clustering with short paths that link even remote parts of a network through only a few connections (Watts & Strogatz, 1998). Small-worldness may therefore support efficient communication between nearby and distant brain regions (Bassett & Bullmore, 2006; Bullmore & Sporns, 2009). Previous studies have identified small-worldness in both human anatomical networks using diffusion MRI tractography (Hagmann et al., 2007) and in functional networks using resting-state fMRI (Achard et al., 2006; Salvador et al., 2005). The small-worldness coefficient *σ* compares clustering and path lengths with those of random networks, using 1 as the reference value. The mean navigation network had a coefficient of *σ* = 1.66, consistent with small-worldness. We next examined whether individual navigation networks also showed small-worldness. Note that some nodes or groups of nodes had no path to the rest of the network in 13 out of 80 individual networks. For these networks, we calculated small-worldness within the largest connected group of nodes. Together, their average coefficient was not significantly higher than 1 (*N* = 80, *M* = 0.96, *SD* = 0.49, *t*(79) = –0.80, *p* = .786; **Figure 1E**). We therefore found no evidence that individual networks showed small-worldness on average.

Third, to examine the role of individual nodes in the mean navigation network, we computed betweenness centrality, which indexes how often a node lies on the shortest paths between other nodes and thus identifies nodes that may act as important hubs (Freeman, 1977; Rubinov & Sporns, 2010). Hub regions were defined as nodes for which betweenness centrality exceeded the average across all nodes by more than 1 standard deviation. Results highlighted the right posterior cingulate cortex (PCC), the bilateral retrosplenial cortex (RSC), the left posterior medial temporal lobe (pMTL), and the right anterior thalamus (aThal) as hub regions (**Figure 1D**).

Altogether, the mean navigation network was not significantly more modular than expected by chance, but it showed small-worldness. We found no evidence for modularity or small-worldness across individual networks. Within the mean network, we identified the right PCC, bilateral RSC, left pMTL, and right aThal as hubs that may facilitate communication between different parts of the navigation network.

### Node centrality of the left retrosplenial cortex is associated with initial navigation improvement across participants

Kong and colleagues (2017) previously linked the topology of the navigation network at rest to self-reported navigation ability. We aimed to replicate and extend these findings, and examine whether network topology was also associated with individual differences in experimentally assessed spatial navigation performance. Participants completed an object-location task in which they learned and recalled the locations of various objects in a virtual-reality arena (thus, they navigated towards an object and indicated its associated location; see Methods for details). Navigation performance was quantified as the distance error in virtual meters (vm) between the indicated and the correct object location, with smaller distance errors indicating better performance. Feedback was provided visually (happy emoji for distance errors <= 10 vm, sad emoji for errors >= 20 vm, neutral emoji for distance errors in-between). We assessed initial navigation improvement on day 1 (mean distance error in training run 1 minus mean distance error in training run 2) and stable navigation performance on day 2 (mean distance error across task runs 1 and 2; see Methods and **Figure 2A-C**). This allowed us to examine associations between network topology and spatial navigation performance both during initial navigation, when differences in navigation ability might be most pronounced, and after 24-hour consolidation, when performance had stabilised.

**Figure 2.**
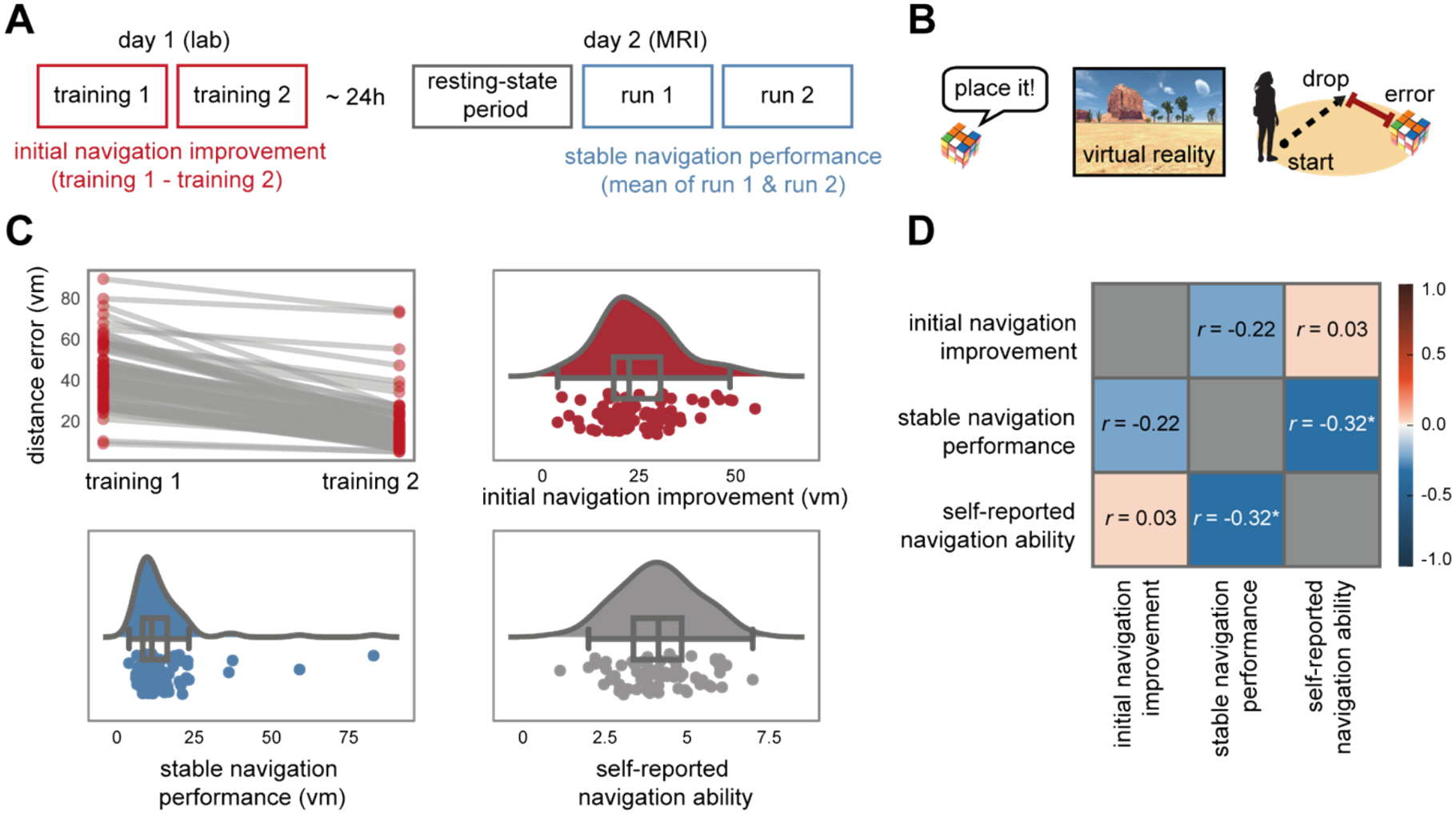
Study timeline, object-location task, and navigation performance. **A.** Overview of the study design and navigation measures. Initial navigation improvement was calculated as the difference in mean distance error between training runs 1 and 2 on day 1. Stable navigation performance was calculated as the mean distance error across task runs 1 and 2 on day 2. **B.** Illustration of the object-location task, in which participants navigated from a random starting position to the remembered location of a target object. **C.** Individual distance errors across the two training runs and distributions of initial navigation improvement, stable navigation performance, and self-reported navigation ability as assessed with the Santa Barbara Sense of Direction Scale (SBSOD). Boxplots indicate the median and interquartile range. Data points represent individual participants. **D.** Pearson correlations among the three navigation measures. Colour indicates the direction and magnitude of each correlation. *Significant at *p* < .05.

We first assessed participants’ navigation performance across the two study days. Two participants had missing data for one of the training runs, leaving 77 participants for analyses of initial navigation improvement. Participants showed an average initial navigation improvement of 24.77 vm on day 1 (*n* = 77, *SD* = 10.16), reflecting a decrease in mean distance error from 43.25 vm (*SD* = 15.09) in training run 1 to 18.48 vm (*SD* = 12.84) in training run 2. On day 2, the average distance error for stable navigation performance was 14.37 vm (*n* = 79, *SD* = 11.19). We next assessed the degree to which initial navigation improvement (day 1), stable navigation performance (day 2), and self-reported navigation ability (SBSODS) were intercorrelated. Initial navigation improvement was not significantly correlated with either stable navigation performance (*n* = 77, *r* = –.219, *p* = .056) or self-reported navigation ability (*n* = 69, *r* = .031, *p* = .800). In contrast, stable navigation performance was significantly associated with self-reported navigation ability (*n* = 71, *r* = –.319, *p* = .007), such that participants with smaller distance errors rated their navigation ability more highly (**Figure 2D**). This overall pattern was virtually unchanged after we median-imputed two values for stable navigation performance that exceeded the sample mean by more than 3 SD. Stable navigation performance was still significantly associated with self-reported navigation ability (*n* = 71, *r* = –.364, *p* = .002), whereas initial navigation improvement remained unrelated to self-reported navigation ability (*n* = 69, *r* = .031, *p* = .800). The correlation between initial navigation improvement and stable navigation performance was attenuated following outlier replacement (*n* = 77, *r* = –.041, *p* = .725), likely reflecting the fact that most participants reached very high performance on day 2 (they were very accurate in placing the objects), independent of their initial navigation improvement.

We then tested whether the topology of individual navigation networks was associated with initial navigation improvement (day 1) across participants. To this end, we fitted a multiple regression model with all graph-theoretical indices (modularity, small-worldness, betweenness centrality of the identified hub regions) as predictors and biological sex and age as covariates. The overall model was significant (*F*(9, 67) = 2.04, *p* = .048, *R^2^_adj_* = .16), and initial navigation improvement was negatively associated with betweenness centrality of the left RSC (β = –.34, *p* = .011; **Figure 3A**). In other words, participants who improved more between the two training runs on day 1 exhibited lower left RSC betweenness centrality. None of the remaining graph-theoretical measures showed a significant association (all *p* > .05; see Table 2 and **Figure 3B**). Biological sex was a significant predictor, with female participants showing greater improvement between the two training runs than male participants (β = –.25, *p* = .036). We repeated the same regression after replacing outlier values with the median. The overall model was no longer significant (*F*(9, 67) = 1.30, *p* = .256, *R^2^_adj_*= .07), but the associations with left RSC centrality (β = *-*.31, *p* = .045) and biological sex (β = *-*.28, *p* = .031) remained significant. To further assess sensitivity to extreme values, we also fitted a rank-based regression. Both the association with left RSC centrality (β = –.33, *p* = .006) and the overall model (*F*(9, 67) = 2.41, *p* = .020) were significant.

**Figure 3.**
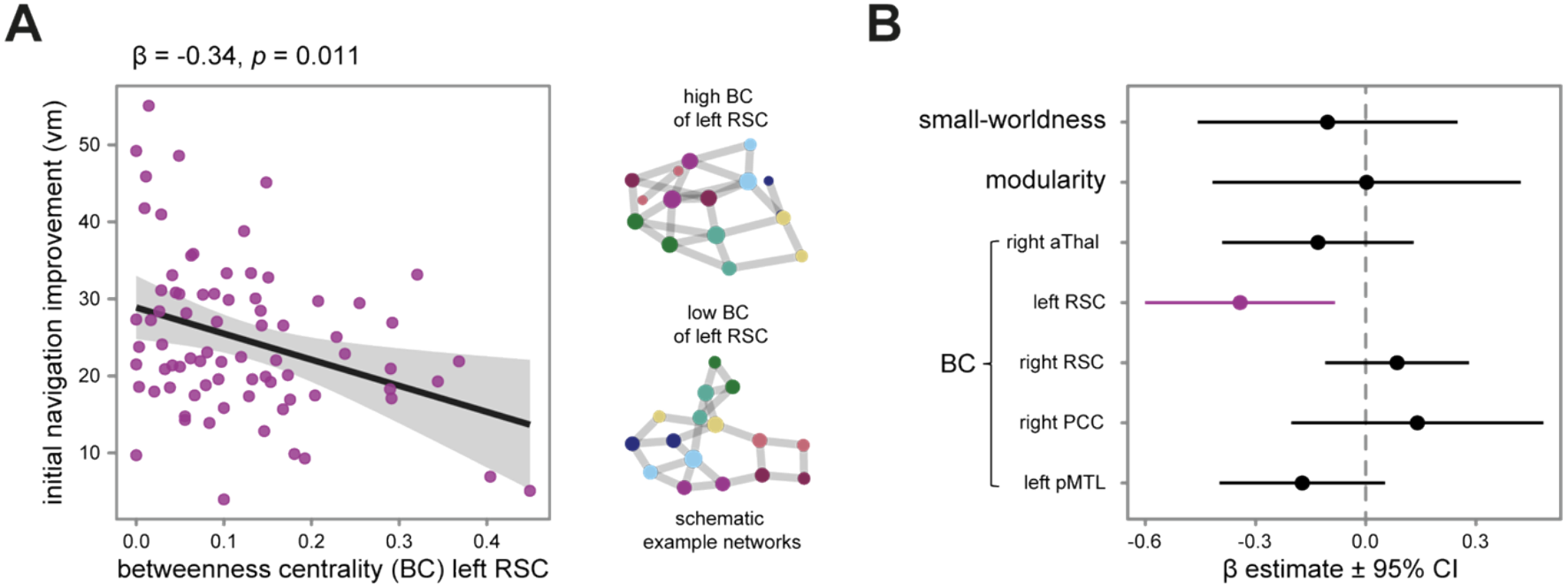
Association between topology of the navigation network and initial navigation improvement across participants. **A.** Association between the betweenness centrality (BC) of the left retrosplenial cortex (RSC) and initial navigation improvement (day 1 in virtual meters, vm). Data points represent individual participants. The regression line shows the model-predicted association with all other graph-theoretical measures, age, and biological sex held constant. The shaded area indicates the 95% confidence interval. The two schematic example networks illustrate high and low betweenness centrality of the left RSC marked in purple. Node size represents the node degree, defined as the number of connections per node. **B.** The forest plot shows standardised regression coefficients (β estimates ± 95% CI) for all graph-theoretical measures included in the model. The significant left RSC coefficient is highlighted in purple.

**Table 1.** Network nodes included in the navigation network.

| Brain region labels & abbreviations |  | MNI coordinates |  |  | Literature source |
|  |  | *x* | *y* | *z* |  |
|---|---|---|---|---|---|
| Left retrosplenial cortex | left RSC | -14 | -52 | 8 | Andrews-Hanna et al. (2010) |
| Right retrosplenial cortex | right RSC | 14 | -52 | 8 |  |
| Left posterior cingulate cortex | left PCC | -8 | -56 | 26 | Andrews-Hanna et al. (2010) |
| Right posterior cingulate cortex | right PCC | 8 | -56 | 26 |  |
| Left anterior medial temporal lobe | left aMTL | -24 | -14 | -16 | Qiu et al. (2019) |
| Right anterior medial temporal lobe | right aMTL | 24 | -14 | -16 |  |
| Left posterior medial temporal lobe | left pMTL | -20 | -36 | -4 | Li et al. (2021) |
| Right posterior medial temporal lobe | right pMTL | 20 | -36 | -4 |  |
| Left occipital place area | left OPA | -32 | -86 | 24 | Li et al. (2021) |
| Right occipital place area | right OPA | 32 | -86 | 24 |  |
| Left prefrontal cortex | left PFC | -48 | 32 | 12 | Wagner et al. (2021) |
| Right prefrontal cortex | right PFC | 48 | 32 | 12 |  |
| Left Precuneus |  | -28 | -74 | 32 | Li et al. (2021) |
| Right Precuneus |  | 28 | -74 | 32 |  |

*Note*. Coordinates specify the position of nodes within the navigation network (nodes were defined as spheres with a 6mm radius, centred on the respective MNI coordinates). Node coordinates were mirrored to obtain left/right hemisphere equivalents. The anterior thalamus was defined using the Morel atlas (Morel et al., 1997).

**Table 2.** Association between topological features and initial navigation improvement.

| Predictor | *b* | SE | 95% CI | β | *p* |
|---|---|---|---|---|---|
| Intercept | 36.85 | 18.62 | [-0.31, 74.01] | – | .052 |
| Small-worldness | -2.71 | 3.70 | [-10.09, 4.67] | -.13 | .466 |
| Modularity | 4.29 | 51.88 | [-99.26, 107.83] | .02 | .934 |
| Betweenness Centrality |  |  |  |  |  |
| Right aThal | -15.55 | 15.71 | [-46.91, 15.81] | -.13 | .326 |
| Left RSC | -33.56 | 12.87 | [-59.24, -7.87] | -.34 | .011* |
| Right RSC | 8.82 | 9.86 | [-10.86, 28.49] | .09 | .374 |
| Right PCC | 12.93 | 15.18 | [-17.37, 43.24] | .14 | .397 |
| Left pMTL | -19.12 | 12.72 | [-44.50, 6.27] | -.17 | .137 |
| Biological sex | -5.16 | 2.41 | [-9.97, -0.36] | -.25 | .036* |
| Age | -0.01 | 0.36 | [-0.73, 0.72] | .00 | .986 |

*Note.* Results of multiple regression testing the association of initial navigation improvement with network topology (*F*(9, 67) = 2.04, *p* = .048, *R*<sup>2</sup><sub>*adj*</sub> = .16). Values in brackets are 95% confidence intervals (CIs). Standard errors are HC3 heteroscedasticity-consistent estimates; CIs and *p*-values are based on these standard errors.
<sup>\*</sup>*p* < .05. <sup>\*\*</sup>*p* < .01.

Next, we asked whether stable navigation performance (day 2) was associated with the topology of the navigation network across participants. We specified a multiple regression model that included all graph-theoretical measures, along with biological sex and age as covariates (as above). The overall model was not significant (*F*(9, 69) = 1.03, *p* = .428, *R^2^_adj_* = .23). None of the graph-theoretical measures or age were significantly associated with stable navigation performance (all *p* > .05; see Table 3). Biological sex, however, was a significant predictor, with male participants showing better stable navigation performance than female participants (β = –.32, *p* = .008). Following outlier replacement, the overall model was significant (*F*(9, 69) = 2.19, *p* = .033, *R^2^_adj_* = .06), but none of the graph-theoretical measures emerged as significant predictors (all *p* > .05). Only biological sex remained significantly associated with stable navigation performance (β = –.36, *p* < .001).

**Table 3.**
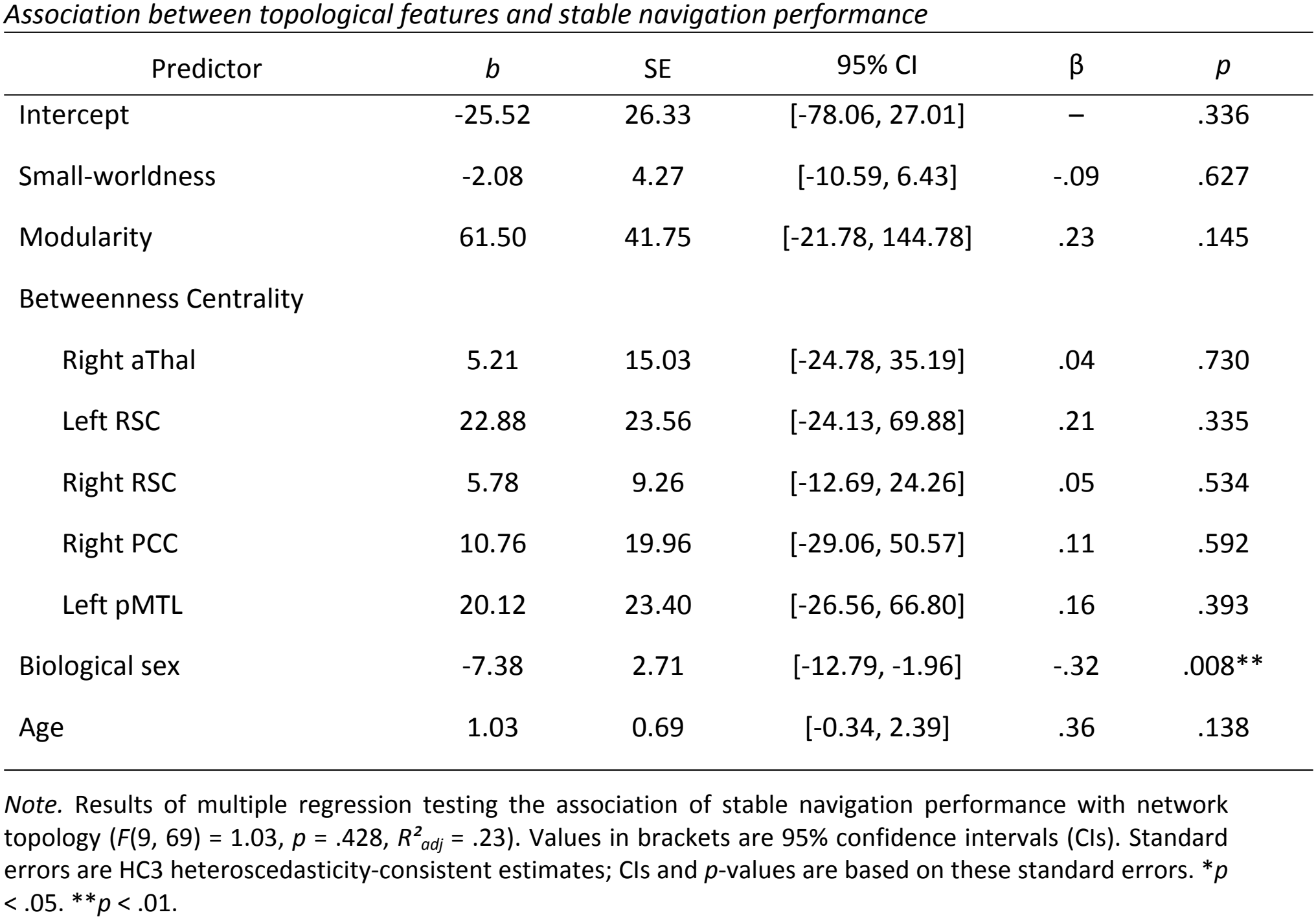
Association between topological features and stable navigation performance.

| Predictor | *b* | SE | 95% CI | β | *p* |
|---|---|---|---|---|---|
| Intercept | -25.52 | 26.33 | [-78.06, 27.01] | – | .336 |
| Small-worldness | -2.08 | 4.27 | [-10.59, 6.43] | -.09 | .627 |
| Modularity | 61.50 | 41.75 | [-21.78, 144.78] | .23 | .145 |
| Betweenness Centrality |  |  |  |  |  |
| Right aThal | 5.21 | 15.03 | [-24.78, 35.19] | .04 | .730 |
| Left RSC | 22.88 | 23.56 | [-24.13, 69.88] | .21 | .335 |
| Right RSC | 5.78 | 9.26 | [-12.69, 24.26] | .05 | .534 |
| Right PCC | 10.76 | 19.96 | [-29.06, 50.57] | .11 | .592 |
| Left pMTL | 20.12 | 23.40 | [-26.56, 66.80] | .16 | .393 |
| Biological sex | -7.38 | 2.71 | [-12.79, -1.96] | -.32 | .008** |
| Age | 1.03 | 0.69 | [-0.34, 2.39] | .36 | .138 |

*Note.* Results of multiple regression testing the association of stable navigation performance with network topology (*F*(9, 69) = 1.03, *p* = .428, *R<sup>2</sup><sub>adj</sub>* = .23). Values in brackets are 95% confidence intervals (CIs). Standard errors are HC3 heteroscedasticity-consistent estimates; CIs and *p*-values are based on these standard errors. \**p* < .05. \*\**p* < .01.

Overall, these results indicate that initial navigation improvement, but not stable navigation performance, was significantly tied to the topology of the navigation network across participants at rest.

### Ceiling effects do not play a role in the reported brain-behaviour association

The negative association between initial navigation improvement and betweenness centrality of the left RSC contrasts with previous findings linking higher RSC centrality to better self-reported navigation ability (Kong et al., 2017). We reasoned that a ceiling effect may have constrained the initial improvement in navigation on day 1. Specifically, participants who performed well in training run 1 may have shown less improvement because their distance errors were already low, whereas participants who initially performed worse would have had more room to improve. Thus, the observed negative association with initial navigation improvement might indirectly reflect an association between performance in training run 1 and left RSC centrality. To examine this possibility, we specified an exploratory moderation model in which initial navigation improvement was predicted by distance error during training run 1, left RSC centrality, and their interaction. Consistent with our previous analyses, the remaining graph-theoretical measures, age, and biological sex were included as additional predictors. The model accounted for a significant proportion of variance in initial navigation improvement (*F*(11, 65) = 4.08, *p* < .001, *R²_adj_* = .40). However, the interaction between distance error during training run 1 and left RSC centrality was not significant (*b* = −1.18, SE = 1.06, 95% CI [-3.30, 0.95], *p* = .272), providing no evidence that the association between left RSC centrality and initial navigation improvement depended on performance in training run 1.

We additionally tested whether left RSC centrality predicted distance error during training run 2, after accounting for the distance error during training run 1. The model again included the remaining graph-theoretical measures, age, and biological sex and explained a significant proportion of variance in the distance error during training run 2 (*F*(10, 66) = 4.24, *p* < .001, *R²_adj_* = .59). After accounting for individual starting performance, the model still estimated smaller distance errors in training run 2 for participants with lower left RSC centrality. However, the association did not reach significance (*b* = 27.37, SE = 15.48, 95% CI [-3.53, 58.28], β = .22, *p* = .082). We therefore could not clearly establish that the association between left RSC centrality and initial navigation improvement persisted after accounting for participants’ starting performance. Together, these analyses provided no detectable evidence of a ceiling effect underlying the negative association between left RSC centrality and initial navigation improvement.

### Associations with self-reported navigation ability

To complement our analyses of spatial navigation performance based on the object-location task, we also examined whether topological features of the navigation network were associated with self-reported navigation ability across participants. Participants completed the Santa Barbara Sense of Direction Scale (SBSOD; Hegarty et al., 2002), which assesses self-reported navigation ability across 15 items on a 7-point Likert scale, with higher scores indicating better self-reported navigation ability. Eight participants were excluded due to missing data, resulting in a sample of 71 participants. We specified a multiple regression model that included all graph-theoretical measures, as well as age and biological sex as covariates. The overall model did not reach significance (*F*(9, 61) = 1.94, *p* = .063, *R²_adj_* = .17), and none of the network-level or centrality measures was significantly associated with self-reported navigation ability (all *p* > .05; see Table 4). Biological sex was significantly associated with SBSOD scores, with male participants reporting better navigation ability than female participants (β = .43, *p* = .002). Following outlier replacement, the overall model remained significant (*F*(9, 61) = 3.32, *p* = .002, *R²_adj_*= .21). None of the graph-theoretical measures was significant, whereas the association with biological sex remained virtually unchanged (β = .45, *p* < .001). Thus, contrary to the results of Kong and colleagues (2017), we found no detectable evidence that self-reported navigation ability was associated with the topology of the navigation network at rest.

**Table 4.**
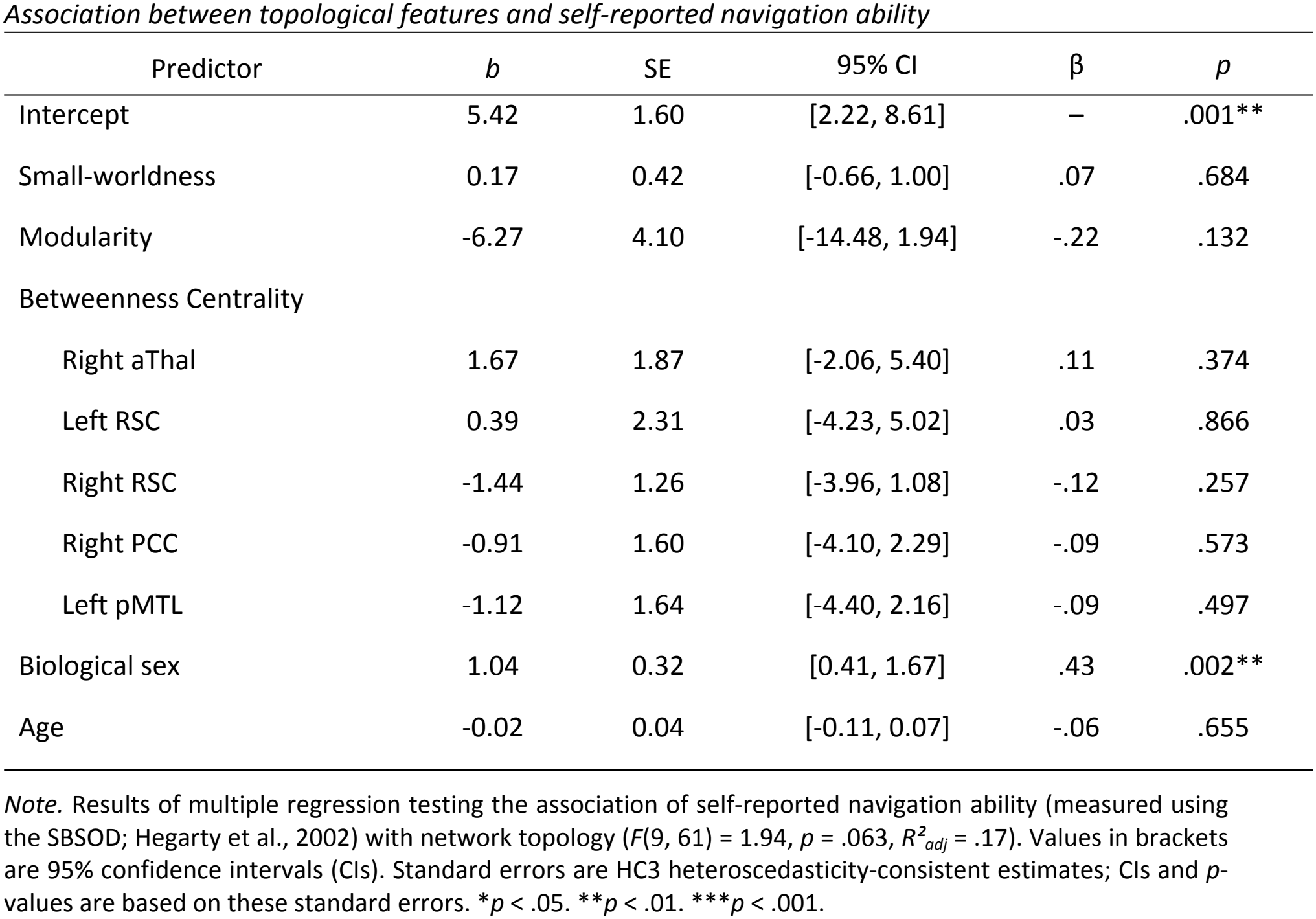
Association between topological features and self-reported navigation ability.

| Predictor | *b* | SE | 95% CI | β | *p* |
|---|---|---|---|---|---|
| Intercept | 5.42 | 1.60 | [2.22, 8.61] | – | .001** |
| Small-worldness | 0.17 | 0.42 | [-0.66, 1.00] | .07 | .684 |
| Modularity | -6.27 | 4.10 | [-14.48, 1.94] | -.22 | .132 |
| Betweenness Centrality |  |  |  |  |  |
| Right aThal | 1.67 | 1.87 | [-2.06, 5.40] | .11 | .374 |
| Left RSC | 0.39 | 2.31 | [-4.23, 5.02] | .03 | .866 |
| Right RSC | -1.44 | 1.26 | [-3.96, 1.08] | -.12 | .257 |
| Right PCC | -0.91 | 1.60 | [-4.10, 2.29] | -.09 | .573 |
| Left pMTL | -1.12 | 1.64 | [-4.40, 2.16] | -.09 | .497 |
| Biological sex | 1.04 | 0.32 | [0.41, 1.67] | .43 | .002** |
| Age | -0.02 | 0.04 | [-0.11, 0.07] | -.06 | .655 |

*Note.* Results of multiple regression testing the association of self-reported navigation ability (measured using the SBSOD; Hegarty et al., 2002) with network topology (*F*(9, 61) = 1.94, *p* = .063, *R*<sup>*2*</sup><sub>*adj*</sub> = .17). Values in brackets are 95% confidence intervals (CIs). Standard errors are HC3 heteroscedasticity-consistent estimates; CIs and *p*-values are based on these standard errors. \**p* < .05. \*\**p* < .01. \*\*\**p* < .001.

## Discussion

In the present study, we characterised the functional organisation of the human navigation network and examined whether its topology was associated with individual differences in spatial navigation performance. Using resting-state fMRI and graph-theoretical analyses, we identified the right posterior cingulate cortex (PCC), bilateral retrosplenial cortex (RSC), left posterior medial temporal lobe (pMTL), and right anterior thalamus (aThal) as hubs of the mean navigation network. Most importantly, lower left RSC betweenness centrality was associated with larger improvements during initial navigation but showed no significant association with stable navigation performance. Contrary to previous reports (Kong et al., 2017), we did not find a significant association with self-reported navigation ability. Overall, our findings highlight the left RSC as a hub of the human navigation network that may be particularly relevant for how we learn to navigate in a new environment.

The central aim of our study was to determine whether network topology was related to how much participants improved as they first learned to navigate in the task environment (initial navigation improvement, day 1), and to how well they performed after an overnight interval for memory consolidation (stable navigation performance, day 2). Characterising the navigation network in terms of its global topological features and hub regions revealed the bilateral RSC, right PCC, left pMTL, and right aThal as hubs of our mean navigation network. These hubs may facilitate communication across the navigation network as they are positioned along many of the shortest paths between other regions (Rubinov & Sporns, 2010). Anatomical tracing studies in rodents and non-human primates support the role of the RSC as a network hub, revealing extensive pathways to medial temporal, parietal, occipital, and thalamic regions (Vann et al., 2009). Human imaging and lesion studies further implicate the RSC in distributed networks involved in spatial navigation (Ekstrom et al., 2017). In our data, the mean navigation network comprised four sub-networks, yet its modularity did not significantly exceed that of random reference networks. The small-worldness observed in the mean network was not evident on average across the individual networks. While our findings thus offer less support for the modular organisation and small-worldness that was previously reported by Kong et al. (2017), the RSC emerged as a hub in both studies. Crucially, we found that the position of the left RSC within individual navigation networks was associated with participants’ initial navigation improvement. This is consistent with previous accounts linking the RSC to several aspects of spatial learning and memory, including landmark learning, the integration of egocentric and allocentric reference frames, and the consolidation and retrieval of spatial knowledge (Byrne et al., 2007; Mitchell et al., 2018; Vann et al., 2009). Specifically, Auger et al. (2015) showed that RSC activity became sensitive to environmental features as participants learned to navigate an unfamiliar virtual environment. The RSC may thus be particularly involved while an environment is still new. In contrast, network topology was not associated with stable navigation performance. This may reflect the design of our task, in which participants repeatedly navigated to the same objects within a relatively simple arena surrounded by salient landmarks. Repeated navigation within the same environment has been associated with a shift from hippocampal towards striatal processing (Iaria et al., 2003; Packard & McGaugh, 1996), and the striatum has been found to support learning object locations relative to landmarks (Doeller et al., 2008). We speculate that, by day 2, participants relied more strongly on striatal processing to locate the objects. The striatum was not part of our predefined network, which may explain why network topology was not associated with stable navigation performance.

Contrary to our hypothesis, betweenness centrality of the left RSC was negatively associated with initial navigation improvement. Note that we found no evidence that participants with lower left RSC centrality improved more, simply because they initially performed worse and therefore had more room to improve in the second training run. Among participants who improved more on day 1, fewer of the direct routes between other regions passed through the left RSC. Communication between nodes of the navigation network may therefore have relied less on the left RSC. However, the left RSC may have supported initial navigation improvement during learning. For instance, Auger et al. (2015) found that functional coupling between the RSC and hippocampus increased as learning progressed. Evidence from language learning further shows that stronger coupling can accompany lower centrality.

Liu and others (2021) found, after one year of second-language learning, increased connectivity between the dorsal anterior cingulate cortex and the pre-supplementary motor area, alongside decreased betweenness centrality of the dorsal anterior cingulate cortex. Connectivity within the navigation network can reorganise depending on how participants engage in a task. Hao et al. (2021) found that the modular organisation of the navigation network was less pronounced during scene viewing than during rest, with connectivity decreasing within one resting-state module and increasing between modules. The extent of such reorganisation has also been linked to learning. In a motor learning task, Bassett and colleagues (2011) found that greater flexibility in how brain regions formed sub-networks predicted subsequent improvement. We speculate that a less central position of the left RSC at rest could be linked to a greater capacity to adjust its connections during navigation learning, potentially underlying the negative brain-behaviour association that we detected.

Alternatively, lower left RSC centrality may reflect the preceding learning experience rather than a pre-existing network configuration that supported learning. Initial navigation improvement was assessed during training on the first study day, whereas resting-state connectivity was measured at the beginning of day 2 (before the remaining two task runs were completed). Therefore, training might have altered RSC centrality such that participants who improved most may have had lower left RSC centrality. Evidence from spatial navigation supports the idea that learning can alter subsequent resting-state connectivity. Woolley et al. (2015) measured resting-state connectivity before and after participants navigated a virtual water maze, both during initial learning and after performance had become stable. They found that connectivity between the posterior hippocampus and dorsal caudate increased specifically after initial learning, and that the magnitude of this change was related to subsequent offline improvement. Measuring resting-state connectivity before and after navigation training would help distinguish whether lower left RSC centrality is already present before learning or develops as participants improve.

The negative brain-behaviour association in our study contrasts with Kong et al. (2017), who linked higher betweenness centrality of the right RSC to better navigation ability. However, unlike our study, Kong et al. (2017) assessed navigation performance directly with a self-report measure. The Santa Barbara Sense of Direction Scale (SBSOD) asks individuals to judge how well they navigate in everyday, large-scale environments (Hegarty et al., 2002). How closely SBSOD ratings correspond to experimentally assessed spatial navigation performance may depend on the specific type of navigation task at hand. Topete et al. (2025), for instance, found that SBSOD scores were associated with pointing performance in a campus-like virtual environment, but not with performance in a grid-like maze. In our sample, self-reported navigation ability was significantly associated with stable navigation performance, but not with initial navigation improvement, suggesting that SBSOD ratings captured how well participants performed rather than how much they improved. Differences in how navigation was assessed may therefore contribute to the contrasting findings regarding RSC-behaviour associations.

We would like to note two limitations. First, although we assessed navigation performance experimentally, participants navigated within a virtual arena rather than a real-world environment. Previous work has linked performance in virtual wayfinding tasks to real-world navigation performance (Coutrot et al., 2019). However, our task focused specifically on learning and remembering object locations, and we did not assess whether participants who performed well in this task also navigated well outside the laboratory. Future studies combining the object-location task with real-world navigation measures could establish whether the association between left RSC centrality and initial navigation improvement also extends to everyday navigation. Second, we observed the relationship between left RSC centrality and initial navigation improvement within a predefined network of 16 regions drawn from previous navigation research (Ekstrom et al., 2017; Li et al., 2021). This network definition allowed us to focus on a core set of regions implicated in spatial navigation, although posterior parietal regions could not be included because they were not fully covered by the resting-state acquisition. The topology of this network was further shaped by the connections retained between its nodes. We retained the strongest 20% of connections for each participant, ensuring that all individual networks contained the same number of connections. Previous work has shown that this proportional approach produces more stable graph-theoretical measures than applying the same correlation threshold to all participants (Garrison et al., 2015). Nevertheless, other node selections or network densities may yield different estimates of modularity and small-worldness and identify different regions as hubs. They may also alter the shortest paths through the network and, consequently, the resulting betweenness centrality values (Drakesmith et al., 2015). Future studies could test whether the association between left RSC centrality and initial navigation improvement holds across different node selections and network densities.

To conclude, we identified the bilateral RSC as hubs in a well-defined network of brain regions known to be engaged in spatial navigation. Across participants, left RSC betweenness centrality was negatively associated with initial navigation improvement. This relationship was not observed for stable navigation performance or self-reported navigation ability, suggesting that the RSC’s network position may be particularly relevant to performance improvements during initial navigation. Together, these findings show that individual differences in initial navigation improvement are reflected in the position of the RSC within the wider network of brain regions at rest.

## Methods

### Participant sample

Eighty participants volunteered for this study (recruited between 10 August 2021 and 6 June 2023; aged 18-34 years, *M* = 22.53 years; 50 females; biological sex determined by self-report; five left-handed). All participants were healthy, had normal or corrected-to-normal vision, provided written informed consent before participation, and received monetary compensation. One participant was excluded because a language barrier prevented them from understanding the task instructions, resulting in a final sample of 79 participants (aged 18-34 years, *M* = 22.54 years; 49 females; five left-handed). Analysis-specific sample sizes were reduced where behavioural or questionnaire data were missing and are reported with the corresponding analyses. The study was reviewed and approved by the ethics committee of the University of Vienna (Vienna, Austria; reference number 00538).

### Study design and procedures

The study consisted of two study sessions conducted on consecutive days (24 hours apart). On day 1, participants completed two training runs of an object-location task in the behavioural laboratory, during which they learned and retrieved the locations of different objects in a virtual environment. On day 2, participants underwent fMRI scanning, beginning with a six-minute resting-state period. During this period, they were instructed to remain awake with their eyes open, maintain their gaze on a white fixation cross presented at the centre of the screen, and to not focus their thoughts on anything specific. Following the resting-state period, participants completed task runs 1 and 2 of the object-location task (inside the MRI scanner; data not reported here). This study was part of a larger project examining the effects of acute stress on spatial navigation, and participants underwent a stress intervention and completed two additional task runs (post-stress; data not reported here). The present study focuses exclusively on resting-state fMRI and behavioural navigation data that was acquired before the stress intervention (and thus, unaffected by stress).

#### Object-location task

Spatial navigation performance was assessed using a well-established object-location task similar to previously reported paradigms (Doeller et al., 2010; Kunz et al., 2015; Stangl et al., 2018). The task placed participants in a first-person perspective within a virtual reality (VR) environment and required them to learn and recall the locations of different objects in space. The VR environment depicted a desert scene centred around a rectangular, walled arena measuring 160 × 160 virtual metres (vm). Participants navigated within the arena to locate four hidden target objects, while landmarks such as sandstone towers, Joshua trees, cacti, other desert plants, railway wagons, and car wrecks were distributed throughout the surrounding scenery (similar to the VR environment used in Wagner et al., 2023). The environment featured sandy ground beneath a blue, cloud-filled sky, with the sun fixed at the arena’s zenith. The VR environment and task were developed using Unity (software version 2019.4.5f1; https://unity.com; see Wagner et al., 2023, for further details). Visual assets representing the landmarks, objects, and avatars were sourced from the Unity Asset Store (https://assetstore.unity.com) and Sketchfab (https://sketchfab.com).

Each trial began with a cue indicating one of four objects that participants were required to “collect” (2 seconds). Participants were then placed at a random starting position within the arena and were asked to navigate to the object’s location. After 30 s, a time warning appeared in the form of a red frame around the screen, indicating that participants had 20 s remaining to decide on the object’s location. The target object was not visible during this period. Once participants reached the location at which they believed the object was located, they confirmed their choice by pressing a button. Navigation performance was quantified as the distance error in virtual meters (vm) between the object’s correct location and the indicated location, with lower values indicating better performance. Participants then received feedback for 1 s (happy emoji for distance errors < 10 vm; neutral emoji for distance errors ≥ 10 and < 20 vm; sad emoji for distance errors ≥ 20 vm). If the distance error exceeded 20 vm, the object appeared at its correct location, and participants were required to navigate towards it and to “collect” it by confirming its location with a button press. This allowed participants to learn the correct object-location associations gradually through trial and error. Each trial was followed by a jittered inter-trial interval of 3-7 s (mean = 5 s), during which a white fixation cross appeared at the centre of the screen. Trial order was pseudorandomised such that the same target object was presented on no more than two consecutive trials. Each task run comprised 24 trials (4 objects × 6 repetitions) and lasted approximately 19 min.

Initial navigation improvement was calculated by subtracting the mean distance error during training run 2 on day 1 from that during training run 1. Higher positive values indicated a greater reduction in distance error and, thus, a greater initial navigation improvement across the two training runs that were conducted in the behavioural laboratory. Stable navigation performance was calculated as the mean distance error across task runs 1 and 2 completed inside the MRI scanner on day 2, with lower values indicating better performance.

#### Santa Barbara Sense of Direction Scale

To complement the task-based measure of navigation performance with a measure of self-reported navigation ability, participants completed the Santa Barbara Sense of Direction Scale (SBSOD; Hegarty et al., 2002). The SBSOD scale comprises 15 items that cover different aspects of real-world navigation in large-scale environments (e.g., reading maps, giving directions, and remembering routes). Participants indicated, on a 7-point Likert scale (1 = “strongly agree”; 7 = “strongly disagree”), whether they agreed with each item, with higher scores indicating better self-reported navigation ability. Positively phrased items were reverse-coded, and a mean score was calculated across all 15 items, with higher scores indicating better self-reported navigation ability.

### MRI Data acquisition

All magnetic resonance imaging (MRI) data were collected at the Neuroimaging Centre of the University of Vienna, using a 3T Skyra MR-scanner (Siemens, Erlangen, Germany) equipped with a 32-channel head coil. During the resting-state period, we acquired 178 T2*-weighted blood oxygenation level-dependent (BOLD) images, using a partial-volume echo-planar imaging (EPI) sequence with the following parameters: repetition time (TR) = 2029 ms; echo time (TE) = 30 ms; number of slices = 30 axial slices; acquisition order = interleaved; field of view (FoV) = 216 mm × 216 mm; flip angle = 90°; slice thickness = 3 mm; in-plane voxel size = 2 mm × 2 mm; parallel imaging with a GRAPPA acceleration factor of 2. Slices were oriented parallel to the long axis of the hippocampus.

A T1-weighted MPRAGE sequence was performed to obtain structural images for normalisation: TR = 2300 ms; TE = 2.43 ms; FoV = 240 mm × 240 mm; flip angle = 8°; voxel size = 0.8 mm isotropic. To facilitate later co-registration of the T1-weighted image with the partial-volume resting-state images, we acquired 10 additional whole-brain EPI images with the following parameters: TR = 2.832 s; TE = 30 ms; number of slices = 42 axial slices; slice order = interleaved acquisition; FoV = 216 mm × 216 mm; flip angle = 90°; slice thickness = 3 mm; in-plane resolution = 2 × 2 mm; parallel imaging with a GRAPPA acceleration factor of 2. This sequence was similar to the partial-volume EPIs but had a longer TR and a greater number of slices to allow for whole-brain coverage.

### MRI Data Preprocessing

MRI data preprocessing was performed in Python (3.8.10) using Nipype (Version 1.8.5; Gorgolewski et al., 2011), the Functional Magnetic Resonance Imaging of the Brain (FMRIB) Software Library (FSL, version 5.0, http://www.fmrib.ox.ac.uk/fsl/), and Advanced Normalization Tools (ANTs, version 2.3.1, https://antsx.github.io/ANTs/). We first discarded the initial six partial-volume resting-state images to allow for T1-equilibration. The remaining resting-state images and the 10 additional whole-brain EPI images were then motion-corrected using MCFLIRT. The T1-weighted structural image was segmented using FAST, and brain extraction was performed using the antsBrainExtraction.sh script with the OASIS template (Avants & Tustison, 2018). Using FLIRT, the partial-volume resting-state images were linearly aligned to the mean whole-brain EPI image, which was in turn aligned to the T1-weighted structural image using boundary-based registration. The T1-weighted image was normalised to MNI space using the antsRegistrationSyNQuick.sh script. The transformation parameters and warp fields obtained during co-registration and normalisation were concatenated and applied to the motion-corrected resting-state images. The resulting images were smoothed using a 3D Gaussian kernel with a full width at half maximum (FWHM) of 6 mm. Finally, motion-related artefacts were removed using ICA-AROMA (Pruim et al., 2015), and a high-pass filter with a cutoff frequency of 0.01 Hz was applied.

### Definition of network nodes

To examine whether the topology of the navigation network was associated with spatial navigation performance, we first defined the network nodes based on the “human navigation network” that was proposed by Ekstrom et al. (2017), a meta-analysis of the human spatial navigation system by Li et al. (2021), and additional work on resting-state networks and spatial navigation (Andrews-Hanna et al., 2010; Qiu et al., 2019; Wagner et al., 2021). The resulting network comprised 16 nodes, with bilateral masks for the retrosplenial cortex (RSC), posterior cingulate cortex (PCC), anterior medial temporal lobe (aMTL), posterior medial temporal lobe (pMTL), occipital place area (OPA), prefrontal cortex (PFC), precuneus, and anterior thalamus (aThal; see Table 1 for an overview and the specific coordinates). The posterior parietal cortex, which has also been implicated in spatial navigation, could not be included because it was not fully covered by the partial-volume resting-state acquisition. For each node, we generated a spherical mask with a radius of 6 mm (117 voxels), ensuring that the masks did not overlap (i.e., no shared voxels between nodes). Node coordinates were mirrored across hemispheres to create bilateral masks. The left (338 voxels) and right (334 voxels) anterior thalamic masks were defined using the anatomical atlas provided by Krauth et al. (2010; © University of Zurich and ETH Zurich, Axel Krauth, Rémi Blanc, Alejandra Poveda, Daniel Jeanmonod, Anne Morel, and Gábor Székely). We combined the anterodorsal, anteromedial, and anteroventral nucleus masks from the atlas, which is based on histological and cytoarchitectonic features defined ex vivo (Morel, 2007).

We next extracted the signal time course from each of the 16 network nodes (averaged across all voxels within a seed mask) and calculated partial correlations between the node time courses. We chose this approach because partial correlations are robust to large-scale effects in the brain, which might otherwise introduce spurious correlations (Marrelec et al., 2006). This resulted in a functional brain connectivity matrix (16 × 16) for each participant. As proportional, sparsity-based thresholds have been shown to yield more stable graph-theoretical measures than absolute thresholds (Garrison et al., 2015), we applied a 20% proportional threshold to participants’ connectivity matrices. Thus, the strongest 20% of network connections were set to 1, indicating the presence of an edge between two nodes. The remaining 80% of connections were set to 0, indicating the absence of an edge. To obtain a mean navigation network, we averaged the individual connectivity matrices. The resulting mean connectivity matrix was then proportionally thresholded at 20% and binarised using the same procedure as for the individual matrices. Thus, we obtained both individual-level network adjacency matrices and a mean network adjacency matrix. These matrices served as inputs for the subsequent graph-theoretical analyses.

### Brain network quantification: Graph-theoretical measures

To quantify the topological features of the navigation network, we used graph-theoretical measures. Based on previous work by Kong et al. (2017), we calculated two network-level measures, modularity and small-worldness, as well as one node-level measure, the betweenness centrality of each node.

Betweenness centrality refers to how often a specific node lies on the shortest paths between all other nodes. In a binary graph, path length is defined as the number of edges, or connections, forming a path (Brandes, 2001). Thus, nodes with high betweenness centrality may play a central role in the network by connecting otherwise distant parts of the network. Betweenness centrality of a node *v* can be defined as

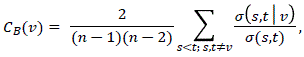

where *n* refers to the number of nodes in the network, *σ(s,t)* to the total number of shortest paths between source node *s* and target node *t*, and *σ(s,t│v)* to the number of those shortest paths that pass through node *v* (Brandes, 2008). We calculated normalised betweenness centrality for each node in both the individual networks and the mean network using the NetworkX function betweenness_centrality (Hagberg et al., 2008), which is based on the algorithm developed by Brandes (2001). Nodes in the mean network whose betweenness centrality exceeded the mean across all nodes by more than one standard deviation were defined as hub regions, indicating their central role in the network.

Modularity refers to the extent to which a network can be divided into modules, which are densely interconnected groups of nodes that form stronger connections among each other than with external nodes (Meunier et al., 2010; Newman & Girvan, 2004).

Modularity *Q* can be defined as

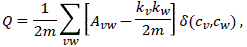

where *m* refers to the total number of edges in the network. *A_vw_* indicates whether an edge exists between nodes *v* and *w*, with *A_vw_* = 0 indicating no edge and *A_vw_*= 1 indicating an edge between the nodes. The degree *k_v_* or *k_w_* refers to the number of edges connected to the respective node. The term *k_v_k_w_*/2*m* represents the expected connection between nodes *v* and *w* in a random network with the same degree distribution. Finally, *δ*(*c_v_*, *c_w_*) equals 1 when nodes *v* and *w* belong to the same community and 0 otherwise (Clauset et al., 2004). Modularity *Q* can range from –0.5 to 1, with higher values indicating a stronger modular structure. Values between 0.3 and 0.7 have been described as typical of networks with strong modular structure (Newman & Girvan, 2004). To quantify modularity, we identified modules in the individual networks and the mean network using the Clauset-Newman-Moore greedy modularity maximisation algorithm (Clauset et al., 2004), implemented via the NetworkX function greedy_modularity_communities (Hagberg et al., 2008). The resulting community partitions were used to calculate a modularity score for each individual network and for the mean network. To assess whether the modularity of the mean network exceeded that expected by chance, we compared the observed modularity score with those obtained from 1,000 configuration-model random networks generated from the mean network’s degree sequence. We calculated a *z*-score relative to the random-network distribution and a one-sided empirical *p*-value as the proportion of random networks with modularity values greater than or equal to the observed value.

Small-worldness refers to the combination of high clustering and short average path length within a network, with a small number of long-range connections linking distant nodes. As described above, shortest path length is defined as the minimum number of edges required to connect two nodes. In a network with high clustering, nodes tend to be connected to their immediate neighbours, such that two nodes, *j* and *k*, which are both connected to a third node *i*, are also likely to be connected to each other (Bassett & Bullmore, 2017). Together, these topological features enable efficient information transfer across the network while preserving local specialisation.

The small-worldness coefficient *σ* was defined as

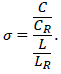

Thus, *σ* was calculated as the ratio of the observed network’s clustering coefficient *C*, normalised by the mean clustering coefficient *C_R_* of the random reference networks, to its characteristic path length *L*, normalised by the mean characteristic path length *L_R_* of the random reference networks. The reference values were obtained from 100 degree-preserving random networks (Humphries & Gurney, 2008). For disconnected networks, small-worldness was calculated from the largest connected component. Values of *σ* >1 indicate greater clustering than expected from the random-network baseline relative to the corresponding difference in path length and are conventionally interpreted as evidence of small-worldness. Computation was performed using the NetworkX function smallworld.sigma (Hagberg et al., 2008).

### Regression analyses

We hypothesised that individual differences in network topology would be associated with initial navigation improvement and stable navigation performance. We further examined whether network topology was associated with self-reported navigation ability. Separate multiple linear regression models were fitted for initial navigation improvement, stable navigation performance, and self-reported navigation ability. In each model, modularity, small-worldness, and the betweenness centrality of the hub regions served as predictors. Participants’ age and biological sex were included as covariates based on previous evidence linking these variables to spatial navigation performance (Moffat, 2009; Yu et al., 2021). Thus, the following regression model was fitted:

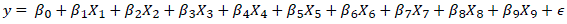

In this model, *y* refers to the dependent variable (i.e., initial navigation improvement, stable navigation performance, or self-reported navigation ability), and β_0_ refers to the intercept. *X*_1_ to *X*_7_ represent the graph-theoretical measures (i.e., small-worldness, modularity, and betweenness centrality of the right aThal, bilateral RSC, right PCC, and left pMTL), and β_1_ to β_7_ represent their corresponding regression coefficients. Biological sex and age are represented by *X*_8_ and *X*_9_, with β_8_ and β_9_ representing their respective regression coefficients. Finally, *ɛ* refers to the error term. All regression analyses were conducted using R (version 4.4.0), and results were evaluated at a significance level of *α* = .05. Primary analyses were conducted using the original values. For sensitivity analyses, graph-theoretical measures, outcome variables, and age were screened for outliers, defined as values more than three standard deviations from the respective variable mean. Identified outliers were replaced with the median of the respective variable. The three-standard-deviation threshold was selected as a conservative criterion that has shown relatively low bias in simulation work comparing outlier-detection methods (Berger & Kiefer, 2021), although this evidence was derived from response-time data.

To explore whether the association between left RSC centrality and initial navigation improvement depended on performance in training run 1, we specified an additional moderation model. Initial navigation improvement served as the outcome, while distance error during training run 1, left RSC betweenness centrality, and their interaction served as predictors. Distance error and left RSC centrality were mean-centred before calculating the interaction term. The remaining graph-theoretical measures, age, and biological sex were included as additional predictors. In a complementary analysis, we examined whether left RSC centrality predicted distance error during training run 2, while controlling for distance error during training run 1. This model included all graph-theoretical measures, age, and biological sex as predictors. Both analyses were exploratory and used the original, non-outlier-replaced values.

Assumptions for all regression models were evaluated using residual diagnostic plots and formal checks of residual normality, heteroscedasticity, multicollinearity, and influential observations. Heteroscedasticity was assessed using the Breusch-Pagan test implemented in the R package performance. To account for unequal residual variances, we used HC3 robust standard errors for all regression analyses (Long & Ervin, 2000; MacKinnon & White, 1985). All reported confidence intervals and *p*-values, including those for the overall model tests, are based on these standard errors.

## Data Availability

Source data to reproduce all findings in this manuscript are available upon request from the corresponding author and will be made openly available upon publication.

## Code Availability

All analyses are based on openly available software or custom code. The custom code is available upon request from the corresponding author and will be made openly available upon publication.

## Funding

This research was funded in part by the Austrian Science Fund (FWF; https://www.fwf.ac.at/) [10.55776/P34775] and by the European Research Council (ERC; https://erc.europa.eu/) [Starting Grant 101164099], awarded to I.C.W. For the purpose of open access, the author has applied a CC BY public copyright license to any author-accepted manuscript version arising from this submission. The funders had no role in study design, data collection and analysis, decision to publish, or preparation of the manuscript.

## Acknowledgements

We thank Thomas Karner, Anna Schranz, Niklas Richter, and Magdalena Linder for their assistance with study coordination and data collection, and Andre Lüttig for his support in implementing the VR task.

## Author contributions

Conceptualisation: L.K., I.C.W.; Methodology: all authors; Software: I.C.W.; Validation: L.P.G., M.S.I.P., I.C.W.; Formal Analysis: L.P.G., M.S.I.P., L.K.; Investigation: L.K.; Resources: I.C.W.; Data Curation: L.P.G., M.S.I.P., L.K.; Writing – Original Draft: L.P.G., M.S.I.P.; Writing – Reviewing & Editing: all authors; Visualisation: L.P.G., M.S.I.P.; Supervision: I.C.W.; Project Administration: I.C.W.; Funding Acquisition: I.C.W.

## Declaration of interests

The authors declare no competing interests.

## Notes

### Competing Interest Statement

The authors have declared no competing interest.

